# Genome-wide DNA methylation signatures associated with lithium response in bipolar disorder: An integrative analysis of peripheral blood and patient-derived neurons

**DOI:** 10.64898/2026.12.14.773943

**Authors:** Luana Spano, Mirko Manchia, Cecilia Carmignoto, Nargess Farhangdoost, Capucine de Bernardi, Yumin Liu, Leonardo Tondo, Pasquale Paribello, Claire O’Donovan, Caterina Chillotti, Raffaella Ardau, Giovanni Severino, Oussama Kebir, Patrick A. Dion, Claudia Pisanu, Alessio Squassina, Guy A Rouleau, Anouar Khayachi, Boris Chaumette, Martin Alda

## Abstract

Lithium is the gold-standard treatment for bipolar disorder (BD), yet only about one-third of patients achieve an optimal and sustained response. The biological mechanisms underlying lithium responsiveness remain poorly understood, and reliable predictive biomarkers are lacking. Epigenetic mechanisms such as DNA methylation may help explain interindividual differences in treatment response.

We performed an integrative epigenomic analysis combining genome-wide DNA methylation profiling in peripheral blood with multi-omic analyses in patient-induced pluripotent stem cells (iPSC)–derived neurons. DNA methylation was assessed in 459 individuals with BD classified as lithium responders (LiR; n = 167) or non-responders (LiNR; n = 292) using the Alda scale. Differentially methylated regions (DMRs) were identified using regression models. In parallel, whole-genome bisulfite sequencing and RNA sequencing were performed in iPSC-derived neurons from 3 LiR and 3 LiNR individuals. Peripheral methylation analyses identified 58 significant DMRs between LiR and LiNR, encompassing 92 genes and showing a predominance of hypomethylation in LiR. Enrichment analyses highlighted pathways related to receptor signaling, inflammatory lipid mediators, and cell adhesion, including cadherin and Wnt signaling. In iPSC-derived neurons, integration of methylation and transcriptomic data revealed convergent alterations in genes involved in neurodevelopment and cell signaling. A multi-tissue convergence was observed in protocadherin-related pathways regulating neuronal connectivity.

Our findings provide evidence for convergent epigenetic alterations associated with lithium response in BD, particularly in protocadherin-related pathways. These findings provide a basis for further investigation of molecular mechanisms underlying lithium response and their potential relevance to biomarker development.

## INTRODUCTION

Bipolar disorder (BD) is a severe mood disorder characterized by episodes of abnormal mood, frequently associated with a risk of suicide and symptoms of psychosis. Affecting approximately 2% of the general population, BD significantly impacts emotional regulation, physical health, cognitive function, and social adaptation (Merikangas et al., 2007). According to the World Health Organization, BD is ranked as the 6th leading cause of disability worldwide (Colombo et al., 2012). The etiology of BD is multifactorial, involving a substantial genetic predisposition as evidenced by twin and family studies (Shih et al., 2004), along with environmental influences, such as early adversity and stressful life events (Marangoni et al., 2016). In recent years, epigenetic modifications, particularly DNA methylation, have gained increasing attention as potential contributors to BD pathogenesis, as they provide a molecular link between genetic susceptibility and environmental exposures (Farhangdoost et al., 2025a; Fries et al., 2016).

Current treatment strategies for BD rely on mood stabilizers, with lithium remaining the most effective treatment for preventing relapse in BD. However, only approximately 30% of patients respond to lithium (Alda, 2017). A major challenge in BD management is the difficulty in predicting lithium response early in the course of treatment; the clinical course of BD is highly variable, and it may take up to two years to differentiate good and poor responders. This highlights the urgent need for predictive biomarkers to guide treatment decisions and improve clinical outcomes. Despite extensive research, robust biomarkers of lithium response remain elusive (Hui et al., 2019; Sportiche et al., 2017). Given its crucial role in gene expression regulation, DNA methylation has emerged as a promising candidate for understanding interindividual differences in lithium response (Farhangdoost et al., 2025b; Fries et al., 2016; Legrand et al., 2021). DNA methylation involves the addition of a methyl group (CH3) to the carbon-5 position of cytosines, typically in CpG dinucleotides, forming 5-methylcytosine. These modifications are generally maintained through cell divisions but remain reversible through active and passive demethylation processes. Investigating such epigenetic modifications may therefore provide valuable insights into personalized treatment strategies for BD (Marie-Claire et al., 2021).

For instance, gene-specific methylation studies have primarily focused on *BDNF*, a gene implicated in neuroplasticity and mood regulation. These studies have reported significant hypermethylation of *BDNF* promoter associated with a decreased gene expression in BD patients compared to controls, whereas patients treated with lithium or valproate exhibit *BDNF* promoter hypomethylation compared to those on other medications (Pisanu et al., 2022). While informative, these candidate-gene approaches remain limited in scope. Recent studies have attempted to translate DNA methylation findings into clinically applicable tools. For example, targeted analyses using Methylation-Sensitive High-Resolution Melting (MS-HRM) assays validated a panel of differentially methylated regions capable of discriminating lithium responders from non-responders, particularly when combined with clinical variables, highlighting the potential of epigenetic biomarkers for treatment stratification in BD (Bourdon et al., 2026). However, such targeted approaches do not capture the full epigenomic landscape or its functional consequences, underscoring the need for integrative genome-wide and cell-type–specific investigations. However, because DNA methylation is deemed to be tissue-specific, studying molecular alterations using peripheral blood alone presents inherent limitations. Recent advances in patient-derived induced pluripotent stem cell (iPSC) technology now allow somatic cells from living individuals to be reprogrammed and differentiated into disease-relevant neuronal cell types while retaining the donor’s genetic background. These models provide a unique opportunity to investigate neurobiological mechanisms and drug responses directly in human neurons, thereby bridging the gap between clinical observations and disease-relevant cellular processes (Farhangdoost et al., 2025b).

Given these considerations, our study aimed to investigate epigenetic signature of lithium response using complementary peripheral and neuronal approaches. We first conducted a genome-wide DNA methylation analysis in a cohort of 459 individuals with BD using whole-blood DNA to identify differentially methylated regions (DMRs) between lithium response groups defined by the Alda score (Sportiche et al., 2017). We then complemented this approach with patient-derived iPSC models by generating neurons from 6 individuals with BD, enabling the exploration of epigenetic and transcriptomic differences between lithium responders and non-responders in a disease-relevant cellular context. In these iPSC-derived neurons, we performed whole-genome bisulfite sequencing to characterize DNA methylation landscapes together with RNA sequencing (RNA-seq) to assess transcriptional profiles. This complementary multi-omic approach allowed us to explore molecular alterations associated with lithium response across distinct biological contexts and to investigate potential relationships between neuronal DNA methylation and gene expression, while providing an exploratory basis for identifying candidate genes and biological processes warranting further investigation.

## EXPERIMENTAL PROCEDURES

### Sample description

Our sample comprised 459 individuals diagnosed with BD, recruited across three clinical sites. A total of 153 participants were recruited in Canada from patients longitudinally followed at specialty mood disorders clinic in Halifax and from the Maritime Bipolar Registry (Scott et al., 2024). Diagnosis of BD was established according to the DSM-IV (Diagnostic and Statistical Manual of Mental Disorders - fourth edition) (Bell, 1994). The remaining participants were recruited in Italy from two sites: the UNICA cohort (n = 141) and the UNICAPSY cohort (n = 165); these participants were enrolled at the Clinical Psychopharmacology Centre, University Hospital Agency of Cagliari, Italy, the Unit of Clinical Psychiatry of the University Hospital of Cagliari and at the Mood Disorder Lucio Bini Center in Cagliari (Chillotti et al., 2009; Fellendorf et al., 2022; Pinna et al., 2020; Tassan Mazzocco et al., 2023). Diagnosis of BD was established according to the DSM-V (Diagnostic and Statistical Manual of Mental Disorders - fifth edition) (American Psychiatric Association, 2022).

To be included in the present study, inclusion criteria were as follows: age over 18 years, bipolar I or bipolar II and euthymic state at the time of DNA sampling. For all participants, the following information was collected: age, sex, lithium response, and lithium treatment at sampling.

Written informed consent was obtained from all participants or their legal representatives. Protocols and procedures were approved by the local Ethics Committee at Nova Scotia Health Authority for the Canada cohort and by the Ethics Committee of the University of Cagliari, Italy (approval number: 348/FC/2013 and PG/2018/11,693) for Italy cohorts.

### Response to Lithium

Response to long-term lithium treatment was assessed for all patients using the Retrospective Assessment of Response to Lithium Scale, also known as the Alda scale (Grof et al., 2002), currently the most widely used measure of lithium response. This score allows an accurate assessment of response to lithium treatment. To classify our sample, we used the following validated threshold (Manchia et al., 2013) for the Alda score: ≥7 to define LiR (lithium responders) and ≤3 to define LiNR (lithium non-responders). Participants with a score between 4 and 6 were not included in the present analysis.

### DNA methylation assay

#### Data processing

For the Italian cohorts, genomic DNA was extracted from the buffy coat using the DNeasy Mini Kit (Qiagen, Germany) according to the manufacturer’s instructions or via a standard salting out method. Extracted DNA was quantified and stored at -80 until further processing. For the Canadian cohort, genomic DNA was isolated from peripheral blood using Puregen blood kit (Qiagen, Ref. 158026), following the manufacturer’s instructions.

The bisulfite conversion of all DNAs was performed using the EZ DNA Methylation-Lightning Kit (Zymo) according to the manufacturer’s instructions. Genome-wide DNA methylation (DNAm) was assessed using the Illumina Infinium MethylationEPIC v2.0 BeadChip (Illumina Inc., San Diego, CA, USA) which contains > 935,000 CpG sites.

Preprocessing of DNAm data was performed using minfi package (Version 1.52.1) (Aryee et al., 2014) on R (Version 4.4.2). Raw DNAm data beta values were obtained, representing the DNAm percentage at each CpG site. A sex check was first conducted using minfi package to eliminate all sex-discordant or sex-outlier samples. Quality control (QC) was then performed to identify any outliers based on median methylated and unmethylated signals intensities for each array and beta density curve analysis. Finally, a bisulfite conversion rate check was performed to eliminate samples that failed bisulfite conversion. ChAMP package (Version 2.29.1) (Tian et al., 2017) was used in addition to remove samples with more than 10% of missing values and to remove probes : 1) with a high detection p-values in more than 50% of samples, 2) with a detection p-values > 0.01, 3) with a bead number < 3 in more than 5% of samples, 4) that do not target CpG sites, 5) that map to multiple genomic locations, 6) located in X and Y chromosomes and 7) that overlap with SNPs (Single-nucleotide polymorphisms). After this step, 459 samples and 875 950 probes remained.

Following these pre-processing steps, we normalized our data in a 2-step Noob+BMIQ normalization (Welsh et al., 2023). Noob normalization was first performed using the minfi package to do a background correction with a dye-bias normalization. Following this normalization, the Beta-Mixture Quantile (BMIQ) normalization was performed using the ChAMP package to correct bias in type-2 probe values and normalize probe intensities. The final beta-value distribution is shown in **Supplementary Figure 1a**.

Principal component analyses (PCA) were subsequently used to evaluate potential technical and biological confounders. Variables related to predicted smoking status, estimated blood cell-type proportions, ancestry, and control probe variation were derived and incorporated into downstream statistical models. To take into account the cellular heterogeneity in the whole blood (Jaffe and Irizarry, 2014), we first estimated cell proportions (CD4+ T, CD8+ T, Natural Killer (NK), B-cells, monocytes and neutrophils) using SeSAMe package (Version 1.24.0) and FlowSorted.Blood.EPIC package (Version 2.10.0) as recommended for EPIC v2.0 (Salas and Koestler, n.d.) and we finally used the first 2 cell principal components (cell_PCs) as covariables in our analysis (**Supplementary Figure 1b**). Since smoking can strongly influence DNA methylation (Joehanes et al., 2016), smoking status was estimated using the EpiSmokEr package (Version 0.1.0) (Bollepalli et al., 2019) and was used to adjust for DNAm differences related to smoking. To take the differences in DNAm levels among different populations (Adkins et al., 2011; Husquin et al., 2018) into account in our analysis, we used ancestry principal components (anc_PCs) as covariables. These PCs were generated from methylation data by converting the beta value from SNPs into genotype according to meffil package (Version 1.4.0) (**Supplementary Figure 1c**) (Min et al., 2018). Principal components derived from control probes (ctrl_PCs) were also generated and included as covariables in our analysis to account for potential technical variation inherent to Illumina methylation arrays. These control probes capture technical artifacts, thereby improving the robustness of our analysis (**Supplementary Figure 1d**) (Lehne et al., 2015).

#### Differentially methylated positions (DMPs)

To identify differentially methylated probes (DMPs) between the two groups (LiR versus LiNR), we first performed a regression analysis using Limma package (Version 3.62.2) (Ritchie et al., 2015). The design model included age, sex, smoking prediction, cohort, the first two cell_PCs, the ctrl_PCs and the anc_PCs as covariates. For ctrl_PCs and anc_PCs, we tested different numbers of PCs to identify the best regression model. To do this, we examined QQ plots (Quantile-quantile plots) to assess the normality of residuals and then determine the best-fitting model. Then, to specifically test the effect of lithium treatment, we included lithium intake at the time of sampling as an additional covariate in the regression model, following the same process described above. Only DMPs with a corrected p-value < 0.05 were retained.

#### Differentially methylated regions (DMRs)

To identify differentially methylated regions (DMRs) between the different lithium response groups, DMRcate package (Version 3.2.1) was used (Peters et al., 2024, 2015) applying the same design models as for DMPs analysis. DMRs were then called using DMRcate with parameters lambda = 1000, C = 2 and pcutoff = 0.05. Only DMRs containing more than 3 CpG sites, showing a maximum methylation difference greater than 2% between conditions and with a corrected p-value (HMFDR from DMRcate) < 0.05 were retained for downstream analyses. DMRs were annotated to genes based on the Illumina EPIC v2 probe annotation, whereby genes associated with CpG sites within each DMR were reported.

### iPSC assay (induced Pluripotent Stem Cell)

#### iPSC line generation and neuronal differentiation

All the iPSCs were reprogrammed from blood samples of consenting individuals. The iPSCs lines from LiR patients with BD (SBP005, 007, 010) and LiNR with BD (SBP001, 002, 004) were reprogrammed from lymphocytes as described previously (Khayachi et al., 2024; Stern et al., 2018) using CytoTune iPS Sendai reprogramming kit (Thermo Fisher Scientific) according to the manufacture’s protocol with the adequate quality control criteria for iPSC validation. iPSCs were cultured on a Matrigel (Corning) coated plate with mTeSR1 medium (STEMCELL Technologies) and neural progenitor cells (NPCs) induction was performed according to Stem cell Technologies protocol with STEMdiffTM SMADi Neural Induction kit (STEMCELL Technologies). On Day0, a single-cell suspension of iPSC was generated using Gentle Cell Dissociation reagent and 10,000 cells per microwell was seeded in an ultralow attachment 96-well plate to generate Embyoid bodies (EBs), cultured in STEMdiff™ Neural Induction Medium + SMADi + 10 μM Y-27632. From Day1 to Day4, a daily partial (3/4) medium change was performed using STEMdiff™ Neural Induction Medium + SMADi. On Day5, EBs were harvested using a wild-board 1ml serological pipettes and 40μm strainer and transferred to a single well of a 6-well plate coated with Poly-L-ornithine hydrobromide (PLO) and laminin before. A daily full medium change was performed from Day6 to Day11. After the neural induction efficiency was determined higher than 75%, Neural rosettes are manually selected using STEMdiff™ Neural Rosette Selection Reagent on Day12 and replated onto a single well of PLO/Laminin coated 6-well plate. With continuous daily full medium change, selected rosette-containing clusters attached, and NPC outgrowths formed a monolayer between the clusters. Neural Progenitor Cells (NPCs) were ready for passage 1 when cultures are approximately 80 -90% confluent (typically at Day17 to Day19). NPCs were maintained using STEMdiff™ Neural Progenitor Medium and ready to differentiate after two passages with Cell Gentle Dissociate Reagent. For the final differentiation into Hippocampal neurons, NPCs were digested with Accutase and then differentiated onto PLO/laminin coated plates/coverslips with final differentiation media which is BrainPhys media (STEMCELL Technologies) supplemented with Glutamax (Fisher), N2, B27, 200nM ascorbic acid (STEMCELL Technologies), 500 μg/ml cyclic AMP (SIGMA), 20 ng/ml brain-derived neurotrophic factor (BDNF, GIBCO), 10 ng/ml Wnt3a (R&D Systems), and 1 μg/ml laminin for 2 weeks; with a medium change of 3 times per week. After 2 weeks of differentiation, final differentiation media is replaced by STEMdiffTM forebrain Neuron Maturation kit (STEMCELL Technologies) until neurons are used. Maturation media were changed twice a week.

#### RNA-seq library preparation and sequencing for iPSC-derived neurons

RNA was extracted from bulk neuronal culture 25 days post-differentiation using RNeasy Mini Kit (Qiagen) according to the manufacturer’s instructions, with optional DNase I treatment. Library preparation from total RNA was performed using NEB rRNA-depleted (HMR) stranded library preparation kit according to the manufacturer’s instructions and sequencing was carried out using Illumina NovaSeq 6000 (150 bp paired-end).

#### Whole genome bisulfite sequencing (WGBS) library preparation and sequencing for iPSC-derived neurons

DNA was extracted from bulk neuronal culture 25 days post-differentiation using DNeasy Blood & Tissue Kit (Qiagen). Whole genome sequencing libraries were generated from 1000 ng of genomic DNA spiked with 0.1% (w/w) unmethylated λ DNA (Roche Diagnostics, Basel, Switzerland) and fragmented to 300–400 bp peak sizes using the Covaris focused-ultrasonicator E210. Fragment size was controlled on a Bioanalyzer High Sensitivity DNA Chip (Agilent Technologies, Santa Clara, CA, USA) and NxSeq AmpFREE Low DNA Library Kit (Lucigen, Middleton, WI, USA) was applied. End repair of the generated dsDNA with 3′ or 5′ overhangs, adenylation of 3′ ends, adaptor ligation, and clean-up steps were carried out as per Lucigen’s recommendations. The cleaned-up ligation product was then analyzed using LabChip GX/GX II (Caliper Life Sciences, Hopkinton, MA, USA). Samples were then bisulfite converted using the EZ-DNA Methylation Gold Kit (Zymo Research, Irvine, CA, USA) according to the manufacturer’s protocol. DNA was amplified by 9 cycles of PCR using the Kapa HiFi Uracil+ Kit (Roche Diagnostics) DNA polymerase (KAPA Biosystems, Wilmington, MA, USA) according to the manufacturer’s protocol. The amplified libraries were purified using Ampure XP Beads (Beckman Coulter, Brea, CA, USA), validated on LabChip GX/GX II (Caliper Life Sciences), and quantified by qPCR amplification with Illumina adapters. The values are read using Lightcycler LC480 (Roche Diagnostics). Sequencing of the WGBS libraries was performed on the Illumina NovaSeq6000 S4 v1.5 using 150-bp paired-end sequencing.

#### WGBS Data processing

Raw paired-end WGBS reads were processed using Bismark v0.24.2 (Krueger and Andrews, 2011). The human reference genome (GRCh38, Ensembl release 112) was prepared using bismark_genome_preparation. Trimmed reads were aligned in non-directional paired-end mode using the Bowtie2 v2.5.1 (Langmead and Salzberg, 2012) backend. PCR duplicates were removed with deduplicate_bismark, and CpG methylation calls were extracted using bismark_methylation_extractor (comprehensive mode, paired-end, cytosine reporting, gzip compression). Quality control metrics and summary HTML reports were generated with bismark2summary.

Resulting CpG methylation reports were used as the primary input for downstream analysis. Bismark CpG reports files were imported into R v4.4.2 using the bsseq package (v1.42) (Hansen et al., 2012). CpG sites with zero coverage were removed, and complementary strands were collapsed to obtain strand-independent methylation calls. Quality control assessments included inspection of empirical methylation distributions and coverage profiles across biological groups.

#### DMRs for WGBS

DMRs analysis between LiR and LiNR were identified using dmrseq v1.26.0 (Korthauer et al., 2019), with analyses restricted to CpG loci covered in all samples. Parameters included a minimum methylation difference of 0.10, a minimum of three CpG sites per region, and a maximum of 1000 permutations. Given the exploratory nature and limited sample size of the iPSC-derived neuron analyses (n=6), we prioritized sensitivity over strict multiple-testing correction and considered regions with nominal p<0.001 as candidate DMRs for downstream functional interpretation.

#### Functional Annotation for WGBS

Significant DMRs were annotated using rtracklayer v1.66.0 (Lawrence et al., 2009) with Ensembl gene annotations (GRCh38, release 112, GTF format). Genomic overlaps were computed using GenomicRanges v1.58.0 (Lawrence et al., 2013), classifying regions as exonic, intronic, or intergenic. DMRs overlapping genes were annotated to all overlapping genes; DMRs without overlap were assigned to the nearest transcription start site (TSS).

#### RNAseq Data processing

Raw RNA-seq reads were quantified at the transcript level using Kallisto (Bray et al., 2016), and abundance estimates were imported into R for gene-level analysis using the tximport package v1.34.0 (Soneson et al., 2015). Transcript-to-gene mapping was derived from the Ensembl Homo sapiens reference annotation (GRCh38, release 112), and transcript-level estimates were summarized to gene-level counts after removal of unannotated features.

Differential expression analyses between LiR and LiNR were performed using DESeq2 v1.46.0 (Love et al., 2014). Lowly expressed genes (total counts ≤10 across samples) were filtered prior to model fitting. Statistical significance was assessed using Wald tests with Benjamini–Hochberg correction, and genes with an adjusted p-value (FDR) < 0.05 were considered differentially expressed. Log2 fold-change estimates were subsequently shrunk using the apeglm method to obtain more stable effect size estimates, particularly for genes with low counts or high dispersion. Importantly, shrinkage was applied only for visualization and ranking purposes, and did not affect statistical testing or adjusted p-values.

#### Enrichment analysis in blood and iPSC

First, genes were manually grouped into functional categories based on gene family structure, annotated biological function (UniProt, GeneCards), and gene biotype information (Ensembl). Second, functional over-representation analyses were conducted using g:Profiler (Kolberg et al., 2023) with the Gene Ontology (GO) and Reactome databases. Pathways with a significance level of p < 0.05 after Benjamini-Hochberg FDR correction were retained. In addition, enrichment analyses were performed using PANTHER pathways, applying Fisher’s exact test with FDR correction (Mi et al., 2019).

## RESULTS

### 1 - Identification of a DNA methylation signature associated with lithium response in blood

To investigate whether lithium response in BD is associated with distinct epigenetic profiles in peripheral blood, we compared genome-wide DNA methylation patterns measured using Illumina EPIC arrays between lithium responders and non-responders as defined by the Alda score.

#### Sample characteristics

Samples without available lithium data, or with an Alda score between 4 and 6 (ambiguous or partial response to lithium) or failing quality control metrics were not considered in this study. A total of 459 samples were available for downstream analyses.

Based on Alda scale scores, individuals were classified as LiR (Alda ≥ 7; n = 167) or LiNR (Alda ≤ 3; n = 292) (**Table 1**). LiR were significantly older than the LiNR group (p < 0.010), whereas sex distribution (p = 0.437) and predicted smoking status (p = 0.347) did not differ significantly between groups. Lithium treatment at sampling differed significantly across groups (p = 0.002) with a higher percentage in the LiR group.

**Table 1.** Sample characteristics from BD individuals.

| **BD individuals** | **LiR** | **LiNR** | **p-value** |
|---|---|---|---|
| N | 167 | 292 |  |
| Alda score | 7 to 10 | 0 to 3 |  |
| Age, mean (+/- SD) | 48.31 (15.12) | 44.23 (13.65) | ***0.010<sup>a</sup>*** |
| Ratio Male/Female | 60 / 107 | 117 / 175 | 0.437<sup>b</sup> |
| Smokers prediction |  |  | 0.347<sup>b</sup> |
| Current Smoker | 40 | 87 |  |
| Former Smoker | 124 | 198 |  |
| Never Smoker | 3 | 7 |  |
| Li at inclusion (yes/no) | 155 / 9 | 234 / 44 | ***0.002<sup>b</sup>*** |

LiR : Lithium Responder ; LiNR : Lithium Non Responder
<sup>a</sup> Wilcoxon-Mann-Whitney Test
<sup>b</sup> Chi2 test

#### Differential DNA methylation associated with lithium response in blood

To identify DNA methylation differences associated with lithium response, we compared lithium responders and non-responders using linear regression models. The final design model used is the following: age, sex, smoking prediction, cohort, the first two cell_PCs, the first 10 ctrl_PCs and the first 2 anc_PCs as covariates. QQ plots indicated appropriate control of test statistic inflation (λ = 1.125, **Supplementary Figure 2a**), supporting the robustness of the model. No significant differentially methylated positions (DMPs) reached genome-wide significance.

Differentially methylated region (DMR) analysis, using the same design model as DMPs analysis (**Supplementary Figure 2a**), identified a total of 58 significant DMRs (false discovery rate–corrected p < 0.05) (**Supplementary Table 1**), encompassing 92 annotated genes (**Supplementary Table 2**), with a minimum of three CpG sites per region. Among the identified DMRs, 11 were hypermethylated and 47 were hypomethylated in LiR compared with LiNR, indicating a predominance of hypomethylation associated with lithium response (**Figure 1A**). Genomic annotation showed that most DMRs were located in promoter regions (62.1%), followed by intergenic regions (17.2%), exons (10.3%), and introns (10.3%) (**Figure 1B**). Stratification by genomic context and direction of effect revealed that promoter-associated DMRs included 27 hypomethylated and 9 hypermethylated regions, while intergenic DMRs were exclusively hypomethylated (10 regions). Within gene bodies, both exonic and intronic compartments contained 6 DMRs each, with a similar distribution of five hypomethylated and one hypermethylated region (**Figure 1C**). To further illustrate the DNA methylation differences identified, we examined the methylation profile across the 12 CpG sites comprising a representative protocadherin-associated DMR. Consistent with the overall predominance of hypomethylated regions in LiR, lower mean DNA methylation levels were observed in responders compared with non-responders across most CpG sites (**Supplementary Figure 3**).

**Figure 1.**
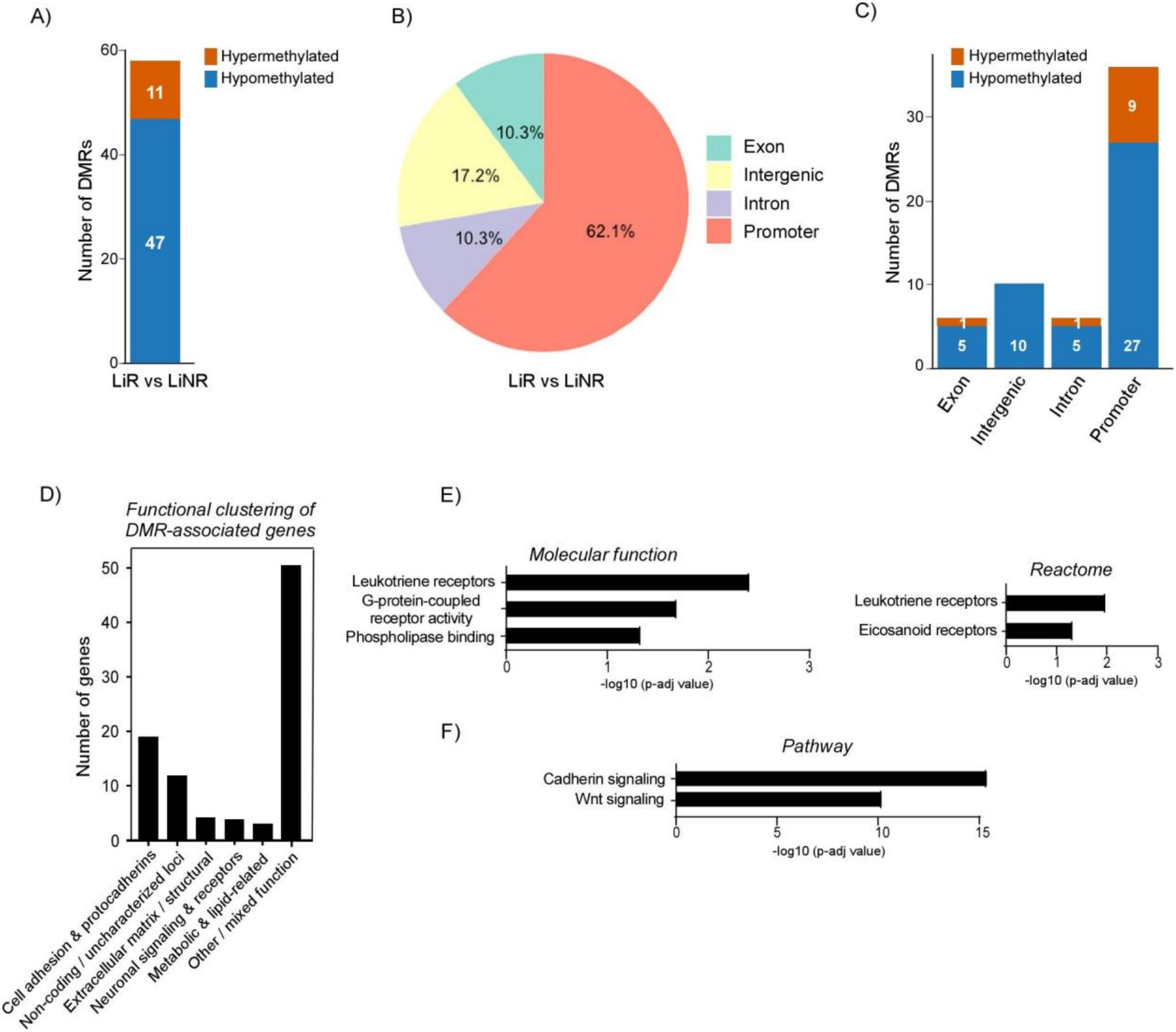
Differential DNA methylation analysis between LiR and LiNR in BD blood using the primary model. A) Barplot showing the number of hypermethylated and hypomethylated DMRs. B) Pie chart showing the genomic distribution of DMRs. C) Barplots showing the distribution of hypermethylated and hypomethylated DMRs according to genomic location. D) Functional clustering of DMR-associated genes. E) Enrichment analysis of pathways using g:Profiler. F) Enrichment analysis of pathways using PANTHER.

Functional characterization of DMR-associated genes revealed consistent patterns across enrichment approaches. Functional clustering highlighted an enrichment of genes related to cell adhesion, including protocadherins. Large categories corresponding to non-coding or uncharacterized loci or genes with mixed functions (**Figure 1D**), suggested a broad and diverse effect of lithium.

Functional over-representation analysis using g:Profiler further supported the involvement of signaling pathways related to inflammatory lipid mediators and receptor activity (**Figure 1E**). Within the Gene Ontology molecular function domain, leukotriene receptor activity showed the strongest enrichment signal, followed by G-protein–coupled receptor activity and phospholipase binding. Consistently, Reactome pathway analysis identified leukotriene receptor and eicosanoid receptor signaling as the most significantly enriched pathways, pointing toward modulation of lipid-mediated signaling pathways with roles in inflammation Pathway analysis using PANTHER independently identified enrichment of cadherin signaling and Wnt signaling pathways (**Figure 1F**), both of which being essential for cell-cell adhesion, neurodevelopmental processes, and synaptic organization. Together, these findings point to epigenetic variation in pathways related to cell adhesion and receptor-mediated signaling, with possible relevance to neurodevelopmental processes and lipid-mediated inflammatory signaling.

#### Impact of lithium treatment at sampling on epigenetic signatures of lithium response

To evaluate whether current lithium treatment influenced the epigenetic differences associated with lithium response, the analyses were repeated by including lithium treatment at sampling as an additional covariate in the regression model. Due to missing data for lithium exposure at sampling, this analysis included 442 participants (164 LiR and 278 LiNR), compared with 459 participants (167 LiR and 292 LiNR) in the primary analysis. This adjusted model showed improved control of genomic inflation (λ = 1.028, **Supplementary Figure 2b**).

Again, no significant DMPs were identified, but region-based analysis detected 43 significant DMRs (**Supplementary Table 3**) corresponding to 61 annotated genes (**Supplementary Table 4**). Among these regions, the majority displayed decreased methylation in responders relative to non-responders, with 34 hypomethylated and 9 hypermethylated DMRs (**Figure 2A**). Genomic annotation indicated that most DMRs were located within promoter regions (55.8%), followed by intergenic regions (20.9%), while exonic and intronic regions each accounted for 11.6% of DMRs (**Figure 2B**). Stratification by genomic context showed that intergenic regions contained 9 hypomethylated DMRs, exonic regions contained 5 hypomethylated and 1 hypermethylated DMR, and intronic regions included 3 hypomethylated and 2 hypermethylated DMRs. Promoter regions harbored the largest number of alterations, comprising 18 hypomethylated and 6 hypermethylated DMRs (**Figure 2C**).

**Figure 2.**
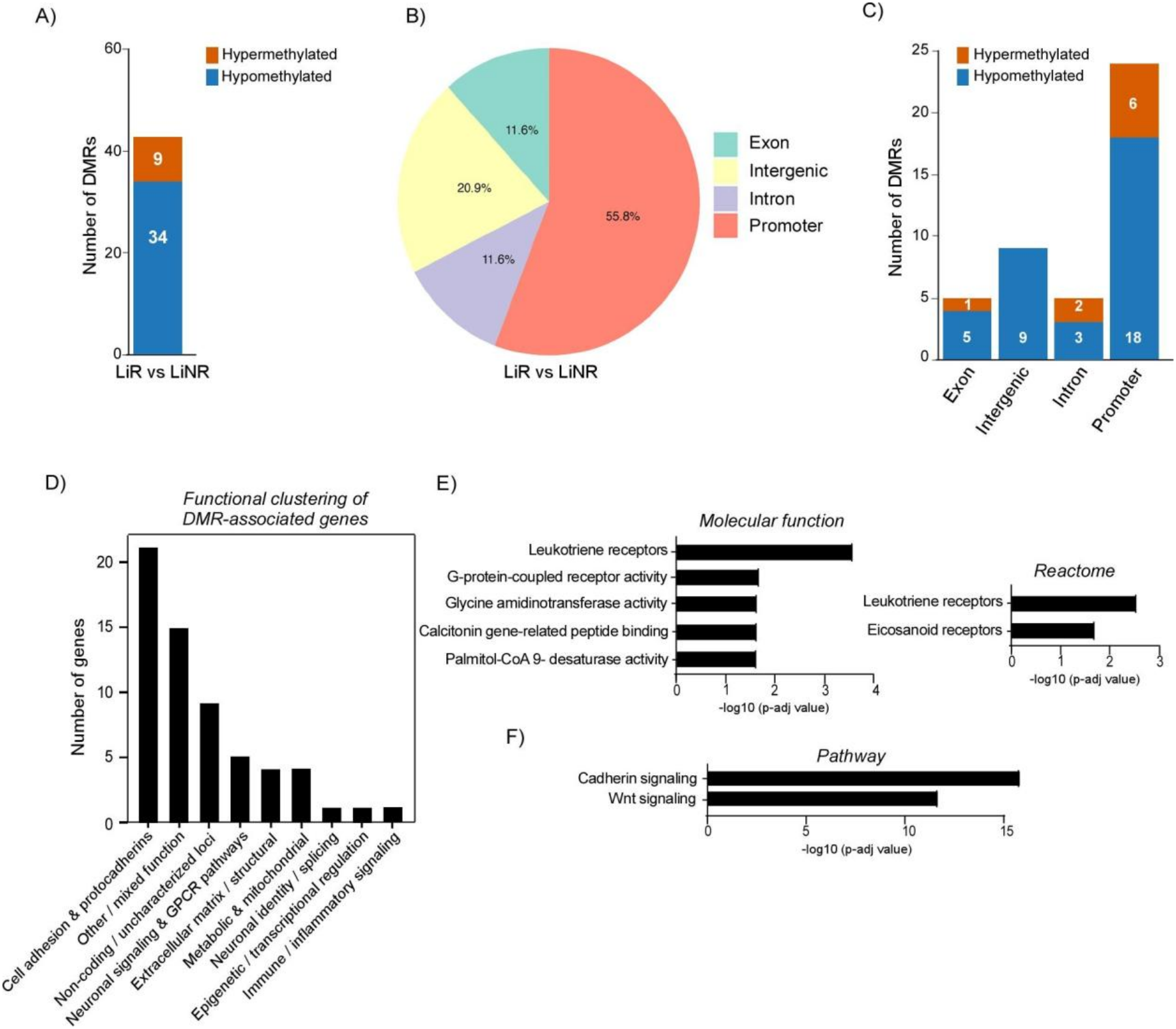
Differential DNA methylation analysis between LiR and LiNR in BD blood using the second model including lithium at sampling as covariables. A) Barplot showing the number of hypermethylated and hypomethylated DMRs. B) Pie chart showing the genomic distribution of DMRs. C) Barplots showing the distribution of hypermethylated and hypomethylated DMRs according to genomic location. D) Functional clustering of DMR-associated genes. E) Enrichment analysis of pathways using g:Profiler. F) Enrichment analysis of pathways using PANTHER.

Including lithium exposure at sampling as a covariate revealed a partially overlapping but distinct set of epigenetic alterations compared with the primary model. Functional clustering of DMR-associated genes highlighted categories similar to the previous analysis, including cell adhesion/protocadherins (**Figure 2D**), with a modest shift in the proportion of genes within each category.

Functional over-representation analysis using g:Profiler indicated that the strongest molecular function signal remained leukotriene receptor activity, consistent with the primary model, but additional categories emerged under the lithium-adjusted model, including glycine amidinotransferase activity, calcitonin gene–related peptide binding, and palmitoyl-CoA 9-desaturase activity. Reactome pathway analysis continued to identify leukotriene and eicosanoid receptor signaling as enriched (**Figure 2E**).

PANTHER pathway analysis again highlighted cadherin and Wnt signaling pathways (**Figure 2F**), with overall enrichment patterns largely overlapping those of the previous model but reflecting the adjusted DMR set.

Together, these observations indicate that accounting for lithium exposure at inclusion uncovers additional DMRs and expands the functional landscape, while maintaining the primary enrichment signals previously observed.

### 2. Epigenomic differences in iPSC-derived neurons from lithium responders and non-responders

To investigate whether the epigenetic differences associated with lithium response observed in peripheral blood could also be observed in a disease-relevant cellular context, we performed genome-wide DNA methylation and transcriptomic profiling in iPSC-derived neurons from individuals with BD classified as lithium responders or non-responders. Given the very limited sample size (n = 3 per group), these analyses were considered exploratory and hypothesis-generating, and the findings should not be interpreted as confirmatory.

#### iPSC-derived neuronal model and quality control

Blood samples were obtained from male individuals with BD belonging to well-characterized lithium-responsive and lithium-non-responsive families. Lymphocytes isolated from these samples were reprogrammed into iPSCs and subsequently differentiated into neurons (Khayachi et al., 2024).

Patient selection was based on detailed clinical phenotyping using the Alda scale, with stringent criteria applied to define lithium response status. Three LiR individuals exhibited Alda scores of 9–10/10, whereas 3 LiNR had Alda scores ranging from 0 to 3/10 (**Table 2**). This selection strategy was intended to maximize the contrast between response groups and limit clinical heterogeneity within this exploratory analysis.

**Table 2.** Sample characteristics for iPSC from BD individuals.

| **BD LiR** |  |  |  |  |  | **BD LiNR** |  |  |  |  |  |
| Sample | Affected | Ethnicity | Sex | Age | Li response | Sample | Affected | Ethnicity | Sex | Age | Li response |
|---|---|---|---|---|---|---|---|---|---|---|---|
| SBP005 | BD | Caucasian | M | 41 | 9/10 | SBP001 | BD | Caucasian | M | 51 | 3/10 |
| SBP007 | BD | Caucasian | M | 34 | 10/10 | SBP002 | BD | Caucasian | M | 58 | 1/10 |
| SBP010 | BD | Caucasian | M | 50 | 10/10 | SBP004 | BD | Caucasian | M | 40 | 0/10 |

LiR : Lithium Responder ; LiNR : Lithium Non Responder

Neuronal differentiation efficiency and cellular composition were assessed using established quality control criteria. As previously reported (Khayachi et al., 2024), no significant differences in neuronal subtype composition or differentiation efficiency were observed between LiR and LiNR-derived neuronal cultures, indicating that downstream epigenomic and transcriptomic analyses were not confounded by differences in cellular composition.

#### DNA methylation profiling by whole-genome bisulfite sequencing (WGBS) in iPSC-derived neurons

Genome-wide DNA methylation landscapes were characterized in iPSC-derived neurons using WGBS. Differentially methylated region (DMR) analyses were performed to explore differences associated with lithium response status (LiR vs LiNR).

Given the limited sample size typical of patient-derived iPSC studies (n = 3 per group), these analyses had limited statistical power, and no regions remained significant after multiple-testing correction. Therefore, the following results should be considered exploratory rather than evidence of statistically established differences. To identify the most robust methylation differences while maintaining stringency for further investigation, an exploratory threshold based on a nominal p-value < 0.001 (unadjusted) was applied.

Using this criterion, 191 DMRs (**Supplementary Table 5**) were identified between LiR and LiNR neurons, including 97 hypermethylated and 94 hypomethylated regions in LiR relative to LiNR (**Figure 3A**). These DMRs were annotated to 167 genes (**Supplementary Table 6**). DMRs were primarily distributed within gene bodies, with 58 hypomethylated and 46 hypermethylated regions located in exons, 20 hypomethylated and 33 hypermethylated regions in introns, and 16 hypomethylated and 18 hypermethylated regions in intergenic regions (**Figure 3B**).

**Figure 3.**
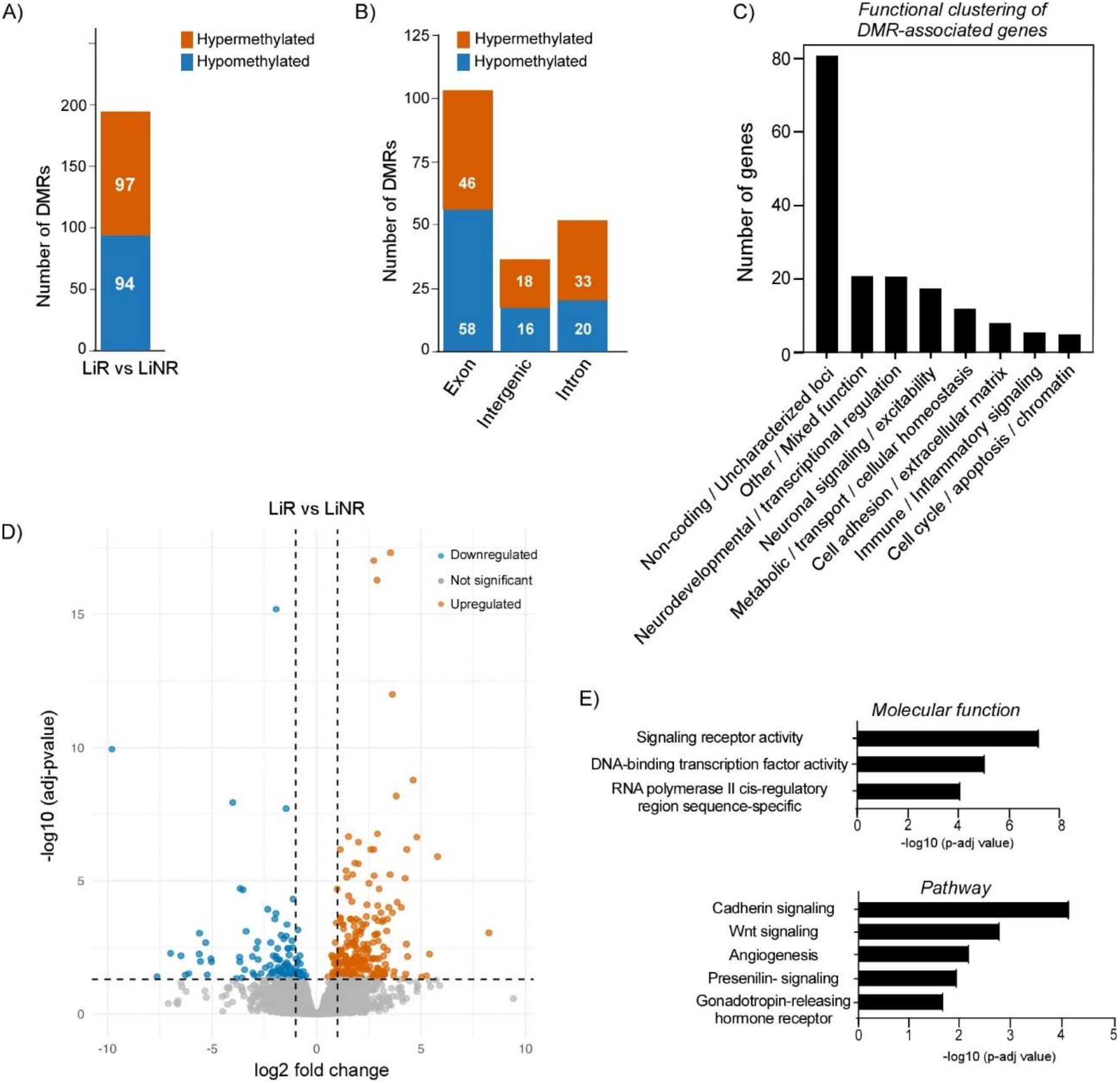
DMRs and DEGs results between LiR and LiNR in iPSC-derived neurons. A) Barplot showing the number of hypermethylated and hypomethylated DMRs. B) Barplots showing the distribution of hypermethylated and hypomethylated DMRs according to genomic location. C) Functional clustering of DMR-associated genes. D) Volcano plot showing the number of upregulated and downregulated DEGs. E) Enrichment analysis of pathways using g:Profiler for Molecular function and PANTHER for Pathway.

Functional clustering of DMR-associated genes showed an enrichment of genes for loci related to non-coding RNA, neurodevelopmental and transcriptional regulation and genes associated with neuronal signaling and excitability (**Figure 3C**).

#### Transcriptomic alterations associated with lithium response

To explore whether the observed epigenetic differences were accompanied by transcriptional changes, RNA sequencing was performed from the iPSC-derived neurons. Differential gene expression analysis identified 360 genes showing differential expression between lithium response status (LiR vs LiNR) at an adjusted significance threshold (FDR < 0.05; **Supplementary Table 7**). Among these, 251 genes were upregulated and 109 were downregulated in LiR compared with LiNR neurons (**Figure 3D**), indicating a predominance of transcriptional activation associated with lithium responsiveness. To obtain more robust effect size estimates, log2 fold changes were shrunk. Applying an additional biologically meaningful effect size filter (|shrunken log2FC| > 0.58, FDR < 0.05) yielded 322 genes, including 250 upregulated and 72 downregulated genes in LiR versus LiNR neurons (**Supplementary Figure 4**).

These differentially expressed genes (DEGs) were enriched in molecular functions related to signaling receptor activity, DNA-binding transcription factor activity, and RNA polymerase II cis-regulatory region sequence-specific binding, supporting the involvement of transcriptional regulation and signal transduction processes. PANTHER Pathway analysis further highlighted enrichment in cadherin signaling, Wnt signaling, angiogenesis, presenilin signaling, and gonadotropin-releasing hormone receptor pathways, suggesting coordinated alterations in cell–cell communication and neurodevelopmental signaling networks (**Figure 3E**). These pathway-level observations provide preliminary indications of biological processes that may warrant investigation in larger neuronal datasets.

#### Overlap between blood-based and iPSC-derived neuronal DNA methylation signatures

To examine whether peripheral epigenetic alterations were also represented in a neuronal disease-relevant model, we compared DMR-associated genes identified in whole blood using Illumina EPIC arrays with DNA methylation profiles obtained by WGBS in iPSC-derived neurons. This analysis was performed using both statistical models (with and without lithium treatment at sampling as a covariate).

No overlap in DMR-associated genes was observed between the blood and iPSC-derived neuronal datasets in either model (**Figures 4A and 4B**). The sets of genes identified in each tissue were largely distinct, although these comparisons should be interpreted cautiously given the small number of neuronal samples and the exploratory nature of the iPSC analysis. Thus, the absence of overlap does not provide evidence that blood- and neuron-derived methylation signatures are biologically unrelated.

**Figure 4.**
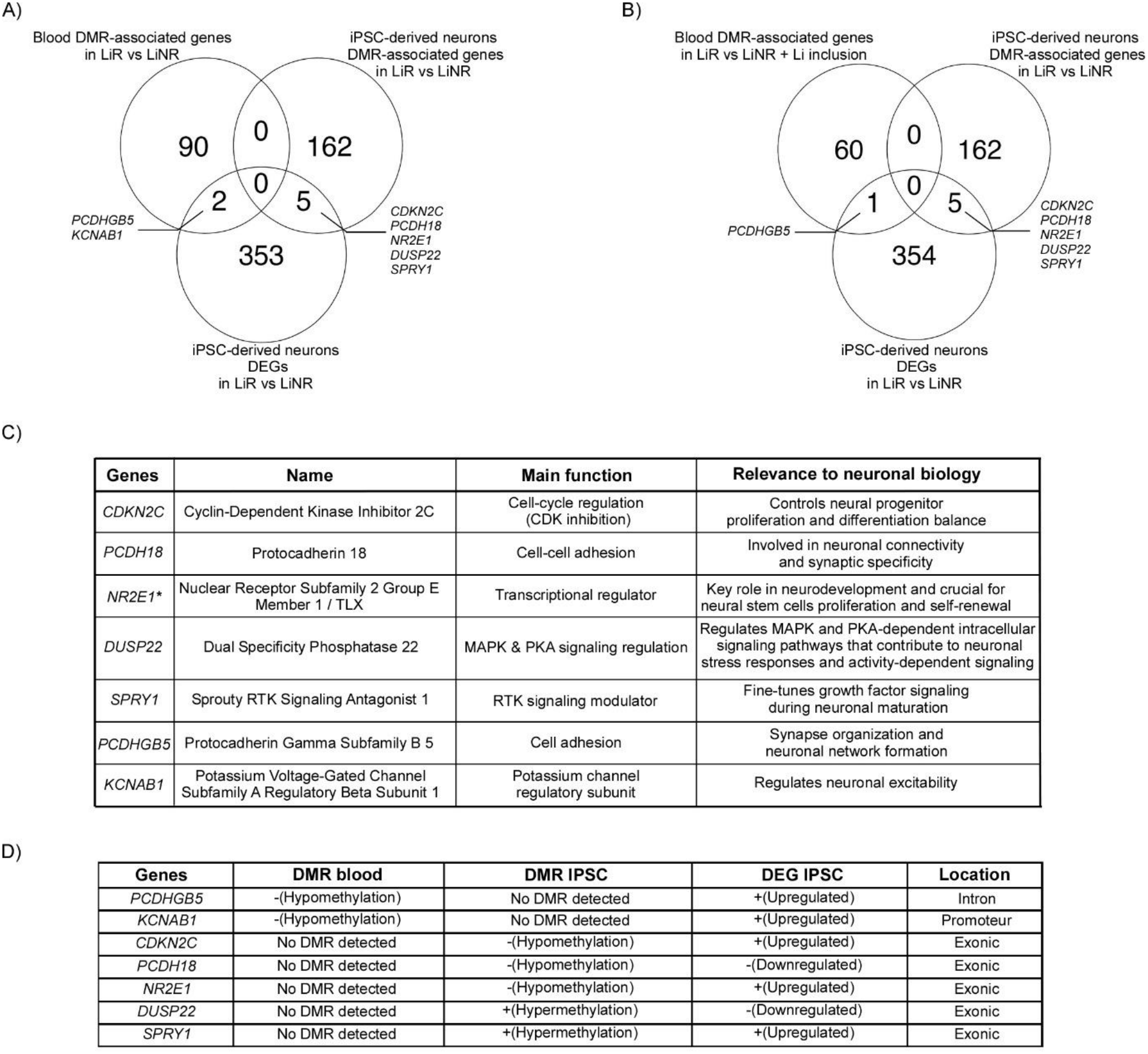
Integration of DNA methylation and gene expression analyses in peripheral blood and iPSC-derived neurons. Venn diagrams showing the overlap between blood DMR-associated genes, neuronal DMR-associated genes, and neuronal differentially expressed genes (DEGs), using (A) the primary blood model and (B) the model adjusted for lithium treatment at sampling. (C) Functional annotation of the seven overlapping genes, highlighting their molecular functions and relevance to neuronal biology. The asterisk indicates a previously reported association with bipolar disorder. (D) Direction of DNA methylation and gene expression changes in LiR relative to LiNR, together with the genomic location of the corresponding DMRs.

#### Integration of neuronal epigenomic and transcriptomic alterations

To investigate the relationship between neuronal DNA methylation and gene expression signatures associated with lithium response, we integrated WGBS and RNA sequencing data generated from the same iPSC-derived neuronal models.

Five overlapping genes were identified: *CDKN2C*, *PCDH18*, *NR2E1*, *DUSP22* and *SPRY1* (**Figure 4A**). This overlap reflects convergence between epigenomic and transcriptomic alterations in neurons related to lithium response. These genes are involved in complementary biological processes, including regulation of cell-cycle dynamics (*CDKN2C*), neuronal differentiation and identity (*NR2E1*), MAPK and PKA signaling regulation (*DUSP22*), modulation of receptor tyrosine kinase signaling (*SPRY1*), and protocadherin-mediated cell–cell adhesion (*PCDH18*). Interestingly, all five genes remained significantly differentially expressed after applying the additional shrinkage-based effect size threshold (|shrunken log2FC| > 0.58), highlighting the robustness of these convergent epigenomic and transcriptomic alterations (**Supplementary Figure 4**), although this should not be interpreted as evidence of robust or independently validated convergence given the limited sample size in iPSC.

Neuronal DEGs were then compared with blood-based DNA methylation signatures, and two genes (*PCDHGB5* and *KCNAB1*) overlapped (**Figure 4B**). *KCNAB1*, which encodes a β-subunit of voltage-gated potassium channels involved in the regulation of neuronal excitability, was no longer significant in the second blood model including lithium at sampling. These two genes remained also significantly differentially expressed after applying the additional shrinkage-based effect size threshold (|shrunken log2FC| > 0.58, **Supplementary Figure 4**).

Although there was no direct overlap between blood-based DMRs and neuronal WGBS-derived DMRs, several genes belong to the same functional families. For instance, *PCDHGB5* (identified in blood) and *PCDH18* (identified in cellular model) are both protocadherins. This observation may point to a potentially shared biological theme involving cell adhesion and neuronal connectivity.

To further characterize the relationship between DNA methylation and gene expression, we examined the directionality of changes observed for the overlapping genes across the different datasets (**Figure 4D**). Among the five genes overlapping between neuronal WGBS and RNA-seq analyses, three exhibited inverse directional patterns between DNA methylation and gene expression. Specifically, *CDKN2C* and *NR2E1* showed hypomethylation with an increased expression, whereas *DUSP22* showed hypermethylation associated with decreased expression. In contrast, *PCDH18* showed both hypomethylation and decreased expression, while *SPRY1* showed increased methylation alongside increased expression. All five neuronal DMRs were located within exonic regions. Regarding the overlap between neuronal DEGs and blood-based DNA methylation signatures, both *PCDHGB5* and *KCNAB1* exhibited hypomethylation in blood together with increased expression in neurons. The corresponding blood DMRs were located within an intronic region for *PCDHGB5* and a promoter region for *KCNAB1*. Overall, these findings reveal heterogeneous directional patterns across the identified genes, highlighting the importance of genomic context when interpreting the relationship between DNA methylation and transcription. (**Figure 4D).**

## DISCUSSION

In this multi-tissue study, we performed an integrative investigation of lithium response in BD by combining genome-wide DNA methylation profiling in peripheral blood from a relatively large clinical cohort of 459 patients with complementary exploratory epigenomic and transcriptomic analyses in iPSC-derived neurons from 6 patients. This approach enabled us to examine lithium-response-associated molecular signatures in two distinct biological contexts, while exploring potential relationships between DNA methylation and gene expression in a neuronal model. Genome-wide DNA methylation analyses in whole blood revealed differentially methylated regions distinguishing LiR from LiNR, with functional enrichment in receptor-related and immune-associated signaling pathways, including leukotriene and G-protein–coupled receptor activity. Accounting for lithium exposure at sampling uncovered additional epigenetic alterations, suggesting both response-related and treatment-associated effects. In parallel, analyses performed in patient-derived iPSC neurons identified epigenomic and transcriptomic differences between LiR and LiNR that showed potentially shared biological themes at the level of biological pathways and gene families, rather than individual genes. Given the very limited sample size of the neuronal analyses (n = 3 per group), these findings should be considered exploratory and hypothesis-generating rather than confirmatory. Integration of neuronal WGBS and RNA-seq data identified coordinated changes in genes involved in neurodevelopmental regulation, cell signaling, and synaptic organization and connectivity. Potential convergence across blood samples and cellular models was observed at the level of gene families, notably protocadherins, supporting the implication of shared pathways related to cell adhesion and neuronal connectivity across tissues, although these observations require validation in larger independent cellular datasets. Overall, our study provides complementary peripheral and neuronal molecular profiles associated with lithium response and highlights candidate genes and biological processes for further investigation in larger independent cohorts and cellular models.

Functional analyses highlighted pathways already associated with BD and response to lithium. The identified cadherin and Wnt signaling pathways, are central to neurodevelopmental regulation, synaptic organization, and intracellular signal transduction. Leukotriene receptor signaling is consistent with accumulating evidence implicating immune and inflammatory signaling in the pathophysiology and treatment response (Dell’Osso et al., 2014; Krebs et al., 2020; Legrand et al., 2021). Lithium has been shown to modulate several of these pathways, including intracellular signaling cascades and immune-related processes, supporting the idea that treatment response may involve coordinated regulation of inflammatory and receptor-based signaling networks (D’Addario et al., 2018; Houtepen et al., 2016).

Importantly, incorporating lithium exposure at the time of sampling into the regression model uncovered an additional set of DMRs while maintaining the primary enrichment signals identified in the main analysis. Under this adjusted model, 43 DMRs corresponding to 61 genes were detected, showing again a predominance of hypomethylation and enrichment in adhesion-related and receptor-mediated signaling pathways. Additional functional categories related to lipid metabolism and glycine-associated processes also emerged. These results suggest that considering current lithium treatment captures epigenetic changes related to both treatment response and lithium exposure, while the main biological pathways remain consistent.

Moreover, the predominance of hypomethylated regions in LiR is consistent with previous reports suggesting global methylation decreases in individuals who respond favorably to lithium treatment (Backlund et al., 2015; Huzayyin et al., 2014). Notably, most DMRs were located in promoter regions, indicating that lithium response–related epigenetic differences preferentially affect regulatory genomic elements.

In contrast to the blood analyses, neuronal methylome profiling identified 191 DMRs corresponding to 167 genes, with slightly more hypermethylated than hypomethylated regions in LiR. Moreover, these neuronal DMRs were primarily located within gene bodies rather than promoter regions, indicating a distinct genomic distribution compared with the blood methylation landscape. Functional annotation revealed enrichment of genes involved in neuronal signaling and excitability, suggesting that neuronal methylation patterns reflect regulatory programs related to neuronal differentiation and cellular identity rather than systemic signaling pathways. Such divergence may reflect, differences in epigenetic dynamics between tissues: DNA methylation in blood is highly plastic and responsive to environmental and pharmacological influences, whereas neuronal methylation patterns established during differentiation tend to be more stable and reflect long-term regulatory programs (Farhangdoost et al., 2025b; Marie-Claire et al., 2023).

Despite these differences, transcriptomic profiling revealed numerous genes differentially expressed between LiR and LiNR, with enrichment in pathways related to receptor signaling, transcriptional regulation, and cell–cell communication. Pathway analyses again highlighted cadherin and Wnt signaling pathways as well as additional signaling networks involved in neurodevelopment and synaptic organization. These observations provide preliminary evidence for the involvement of these biological processes in the neuronal profiles of LiR and LiNR.

Our findings are also consistent with recent work by Zafrilla-López et al. (Zafrilla-López et al., 2024), who reported associations between lithium response and DNA methylation at loci related to GSK3 signaling. GSK3 is a central regulator of the Wnt pathway, which we also identified in our blood- and neuron-based analyses through enrichment of cadherin and Wnt signaling pathways. This convergence across independent studies reinforces the idea that lithium’s therapeutic effects may involve modulation of Wnt/GSK3-mediated signaling cascades, impacting neurodevelopmental processes, synaptic organization, and intracellular signaling in both peripheral and neuronal compartments. These results provide cross-validation of our observations and strengthen the biological plausibility of Wnt/GSK3 as a key pathway in lithium response.

Comparison of methylation signatures across tissues revealed no direct overlap between DMR-associated genes in blood and neuronal WGBS data, indicating that peripheral and neuronal epigenetic landscapes may capture distinct aspects of lithium response biology. However, convergence was observed at the level of biological pathways and gene families. For example, protocadherin-related genes appeared across tissues, including PCDHGB5 in blood and PCDH18 in neurons, suggesting that lithium response may involve coordinated modulation of cell adhesion and neuronal connectivity even when specific loci differ. Protocadherins are known to play critical roles in neuronal identity, synaptic specificity, and activity-dependent circuit organization (Flaherty and Maniatis, 2020; Peek et al., 2017).

Integration of neuronal methylome and transcriptome data further identified five overlapping genes - *CDKN2C, PCDH18, NR2E1, DUSP22* and *SPRY1*. These genes participate in complementary processes including cell-cycle regulation, neurodevelopmental transcriptional control, MAPK and PKA signaling regulation, and receptor tyrosine kinase modulation. Their convergence across epigenomic and transcriptomic datasets suggests that lithium response in neurons coordinated regulatory effects affecting neuronal differentiation, signaling dynamics, and synaptic organization. Analysis of the directional changes in DNA methylation and gene expression provided additional insight into the relationship between these two molecular layers. Among the five overlapping neuronal genes, *CDKN2C* and *NR2E1* showed hypomethylation with increased expression, whereas *DUSP22* showed hypermethylation associated with decreased expression. In contrast, *PCDH18* exhibited both hypomethylation and decreased expression, while *SPRY1* showed increased methylation alongside increased expression. All five neuronal DMRs were located within exonic regions. These heterogeneous patterns highlight the complex relationship between gene-body DNA methylation and transcription, which does not necessarily follow the inverse association commonly observed at gene promoters (Jjingo et al., 2012). Indeed, gene-body methylation has been implicated in additional regulatory processes, including transcriptional elongation and alternative splicing, suggesting that its functional consequences may depend on the genomic context rather than a uniform effect of DNA methylation on transcription (Jones, 2012; Shukla et al., 2011).

When neuronal transcriptional changes were compared with blood-based methylation signatures, only a limited overlap was observed. In the primary blood model, two genes (*PCDHGB5* and *KCNAB1)* overlapped with neuronal DEGs, while only *PCDHGB5* remained when lithium exposure at sampling was included in the model. *KCNAB1* encodes a regulatory subunit of voltage-gated potassium channels that modulate neuronal excitability. Dysregulation of potassium channels has been repeatedly implicated in BD and may contribute to altered neuronal firing and network stability (Judy and Zandi, 2013; Khayachi et al., 2024), processes closely related to lithium’s known effects on neuronal activity. The disappearance of the *KCNAB1* overlap after adjusting for lithium exposure suggests that some peripheral methylation signals may be more dynamic and could reflect mode of action of lithium treatment rather than stable markers of lithium response. Interestingly, both *PCDHGB5* and *KCNAB1* showed hypomethylation in blood together with increased expression in neurons. Although these directional patterns are of interest, methylation and expression were measured in different biological compartments, preventing the establishment of a direct relationship between peripheral methylation and neuronal transcription. Interestingly, the KCNAB1 DMR was located within the promoter region, where DNA methylation is frequently inversely associated with gene expression. However, this potential relationship could not be directly assessed in our study due to the absence of blood gene expression data.

Several of the overlapping genes identified in our integrative analyses have previously been implicated in BD or other neuropsychiatric disorders. *NR2E1 (TLX)* is a transcriptional regulator that plays a key role in neural stem cell proliferation and neurodevelopment and has been genetically associated with BD in candidate gene studies and linkage analyses at chromosome 6q21–22 (Kumar et al., 2008). *DUSP22* encodes a dual-specificity phosphatase involved in the regulation of MAPK signaling pathways and has also been linked to modulation of PKA/CREB-related signaling pathways. MAPK/ERK and PKA/CREB signaling plays a central role in synaptic plasticity, activity-dependent transcription and neuronal adaptation (Sanchez-Mut et al., 2014; Sweatt, 2004). Dysregulation of these intracellular signaling pathways has been implicated in the pathophysiology of bipolar disorder and in the mechanisms of action of mood stabilizers (An et al., 2021; Manji et al., 2003). *KCNAB1*, which encodes a regulatory subunit of voltage-gated potassium channels, contributes to the control of neuronal excitability, a process increasingly implicated in the pathophysiology of BD and in lithium’s stabilizing effects on neuronal firing and network activity (D’Adamo et al., 2020; Judy and Zandi, 2013; Stern et al., 2020). In addition, members of the protocadherin family, including *PCDH18* and *PCDHGB5*, are involved in neuronal cell adhesion and synaptic specificity, processes essential for neuronal identity and circuit organization (Basu et al., 2015;

Flaherty and Maniatis, 2020). Interestingly, recent network-based multi-omics analyses have independently identified the focal adhesion pathway as being associated with lithium response, further supporting the involvement of cell adhesion mechanisms in lithium responsiveness. Although protocadherins and focal adhesion molecules mediate distinct forms of adhesion (cell–cell versus cell–matrix), both systems converge on the regulation of cytoskeletal organization, neuronal connectivity, and synaptic plasticity (Niemsiri et al., 2024). The identification of these genes across our epigenomic and transcriptomic analyses therefore strengthens the link between lithium response and biological pathways related to neuronal connectivity and excitability.

Collectively, these findings support a model in which lithium response in BD is not defined by a single molecular lesion but by multilayered regulatory differences detectable across biological compartments. Peripheral tissues may capture dynamic epigenetic signals influenced by treatment exposure and immune-metabolic signaling pathways, whereas patient-derived neurons may reveal more stable regulatory alterations affecting neuronal development, adhesion, and intracellular signaling networks. Notably, our results are compatible with clinical observations suggesting that neurodevelopmental alterations are associated with poorer lithium response (Lefrere et al., 2025). This complementary architecture may help explain the difficulty in identifying universal peripheral biomarkers, while highlighting the value of integrative approaches combining clinical cohorts and disease-relevant cellular models.

A notable observation from our analyses is that a substantial proportion of DMR-associated loci corresponds to non-coding or poorly annotated genomic regions. Although this may initially appear as a limitation, it is consistent with the emerging understanding of the genetic architecture of complex neuropsychiatric disorders. Large-scale genome-wide association studies (GWAS) have shown that most risk variants for psychiatric disorders are located in non-coding regions of the genome, where they are thought to influence disease risk by altering regulatory elements and transcriptional control regions rather than directly modifying protein sequences (Cano-Gamez and Trynka, 2020; Lynall et al., 2022; Zhang and Lupski, 2015). Indeed, many schizophrenia and other psychiatric risk loci map to regulatory genomic elements active in neuronal tissues, highlighting the importance of gene-regulatory mechanisms in disease biology (Lynall et al., 2022). DNA methylation changes in these regions may therefore exert their effects indirectly through distal regulatory mechanisms, including modulation of enhancer activity, transcription factor binding, or chromatin accessibility, ultimately influencing gene expression programs relevant to neuronal function and plasticity. At the same time, the limited functional annotation of many non-coding loci complicates biological interpretation. This lack of annotation may partly explain why identifying universal peripheral biomarkers of lithium response has proven challenging, as relevant regulatory elements may operate in a cell-type–specific or context-dependent manner that is not easily captured by current genomic annotations. Taken together, our findings are consistent with the broader view that epigenetic and genetic risk architecture in psychiatric disorders is largely regulatory, emphasizing the need for future studies integrating methylation data with neuronal regulatory maps, chromatin interaction datasets, and single-cell epigenomic atlases to better resolve the functional impact of these non-coding regions.

Several limitations should be considered. Although the blood cohort was the largest so far for an epigenomic study of lithium response, neuronal analyses were performed in a limited number of iPSC lines, meaning that these findings should be considered preliminary and require replication in larger cellular models. Moreover, even if whole blood offers scalability and clinical relevance, it remains an indirect proxy for brain tissue. While our iPSC-derived neuronal data provide a complementary disease-relevant cellular model, in vitro models cannot fully capture the complexity of in vivo neural circuits. Additionally, DNA methylation was assessed using different platforms in the two tissues (Illumina EPIC v2.0 arrays in whole blood and WGBS in iPSC-derived neurons), which may introduce methodological heterogeneity and limit direct comparability. Furthermore, RNA-seq data were not available for whole blood, precluding paired methylation–expression analyses across tissues. Finally, while the Alda score remains the gold standard for lithium response phenotyping, some degree of clinical heterogeneity is unavoidable (D’Addario et al., 2012), including the type of the disorder, the duration of disease and treatment and the exposure to various environmental factors. Future studies integrating longitudinal designs, additional brain-relevant cell types, and multi-omic profiling will be critical to test the reproducibility of the candidate signatures identified here and to further refine lithium response biomarkers.

In conclusion, this study provides an integrative perspective on the molecular alterations associated with lithium response in bipolar disorder by combining genome-wide DNA methylation profiling in a large clinical cohort with exploratory epigenomic and transcriptomic analyses in patient-derived iPSC neurons. This complementary approach highlights distinct but potentially related biological processes across peripheral and neuronal systems, offering new insights into the molecular complexity of lithium responsiveness. Although the neuronal findings require validation in larger independent cohorts, our results identify candidate genes and regulatory pathways that warrant further investigation. Together, these findings advance our understanding of the molecular basis of lithium response and may contribute to future biomarker discovery and the development of personalized treatment strategies in bipolar disorder.

## Acknowledgements

We would like to thank Helene Catoire who handled the biological samples, Jing Bai who assisted us with the administrative process as well as Alexandre Gestin and Dan Spiegelman for their bioinformatic support. WGBS library preparation and sequencing were performed by the McGill Genome Center platform.

