## supplementary figures for "Genome-wide DNA methylation signatures associated with lithium response in bipolar disorder: An integrative analysis of peripheral blood and patient-derived neurons"

**SUPPLEMENTAL INFORMATION**

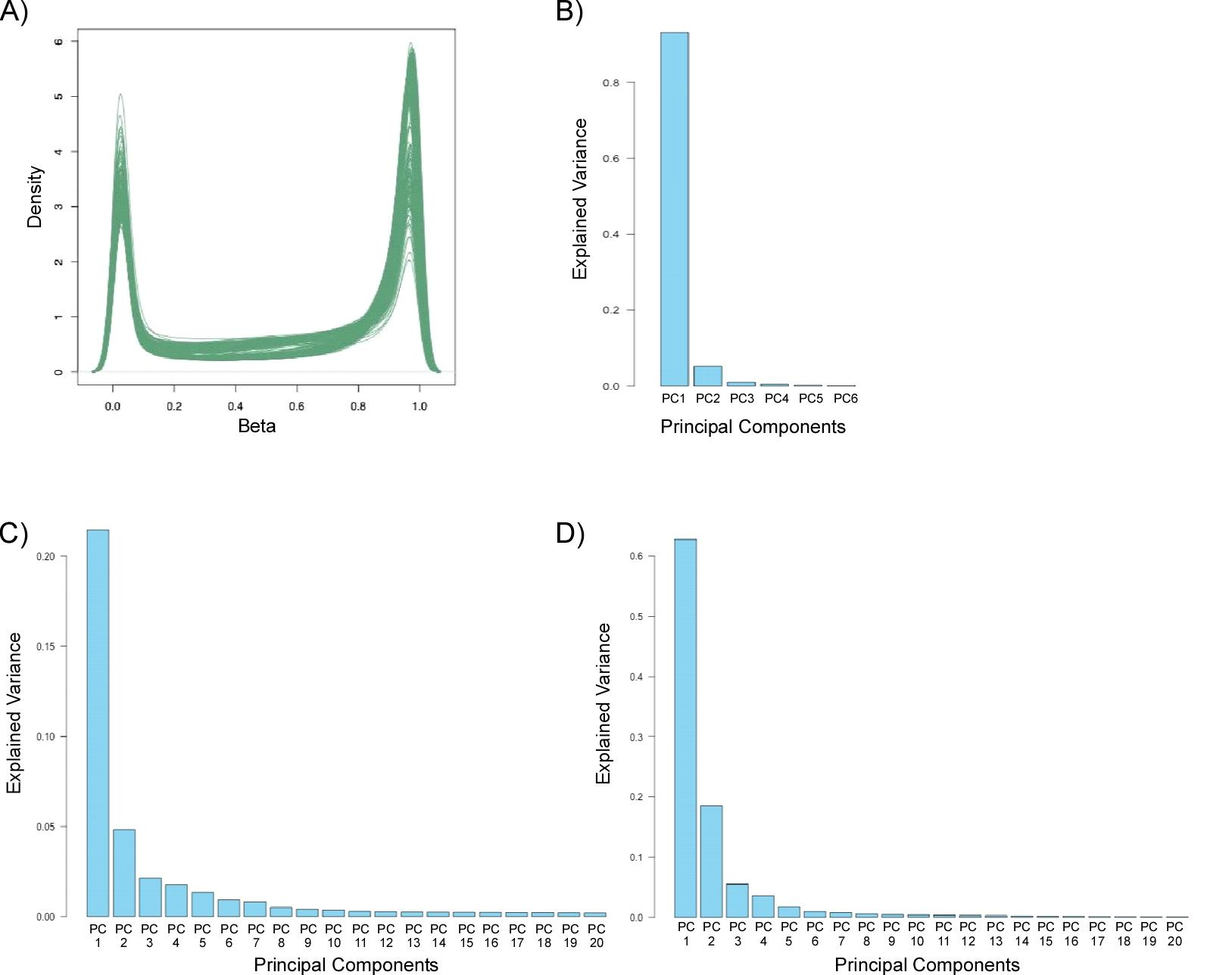

**Supplementary Figure 1**. A) Beta distribution after Noob + BMIQ normalization. B) Explained Variance by Cell_PCs. C) Explained Variance by Anc_PCs. D) Explained Variance by Ctrl_PCs

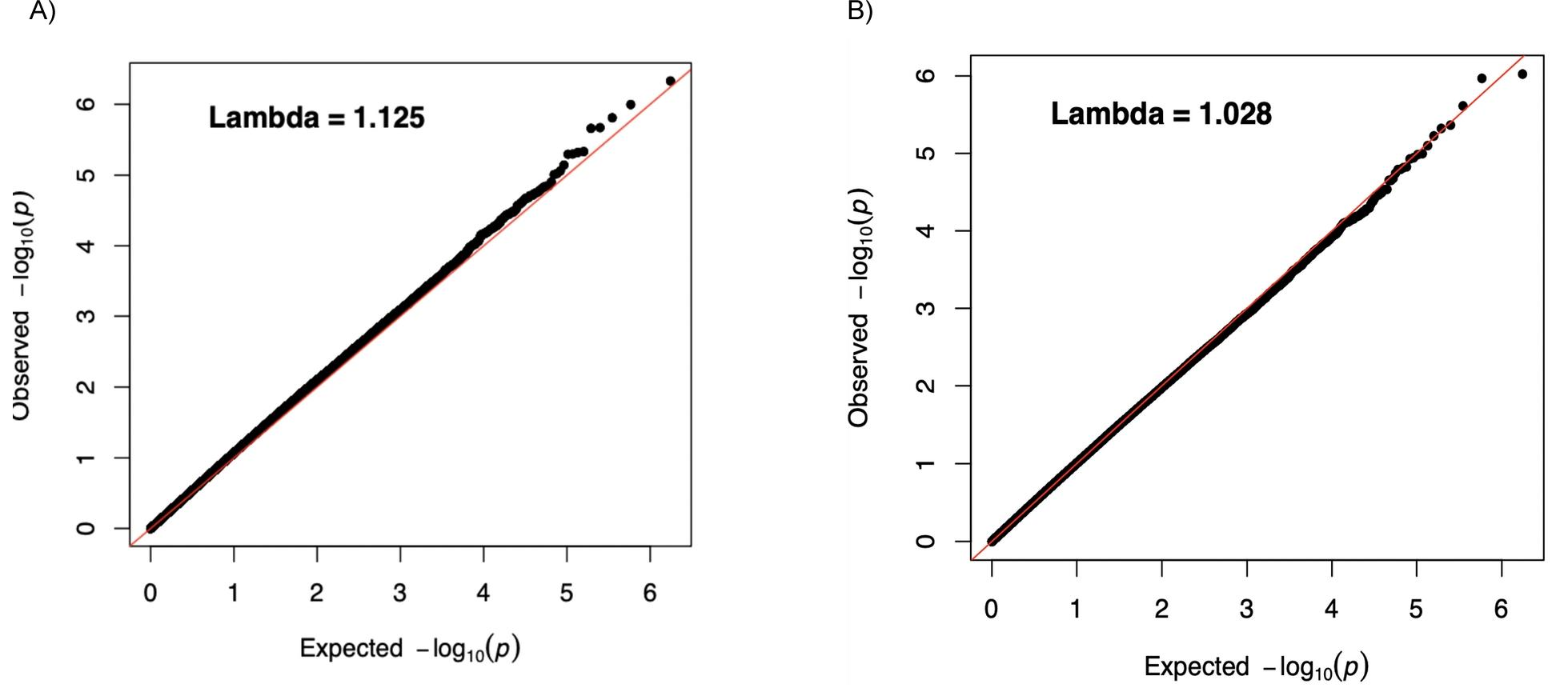
**Supplementary Figure 2.** QQ-plots of the chosen design model for DMPs analysis for LiR versus LiNR in blood in A) the primary model and B) the second model including lithium at sampling as covariables.

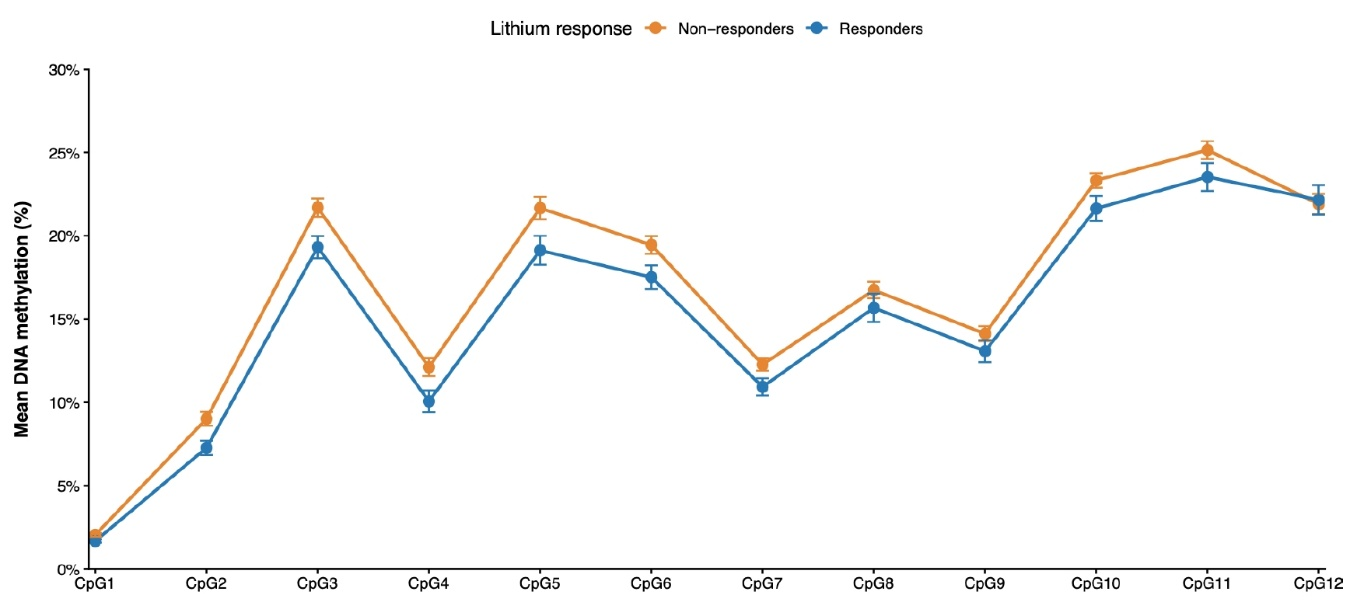
**Supplementary Figure 3. DNA methylation profiles of protocadherins DMR of LiR and LiNR individuals.** Mean DNA methylation levels (%) across 12 CpG sites within the DMR in lithium responders (LiR) and non-responders (LiNR). Error bars represent the standard error of the mean.

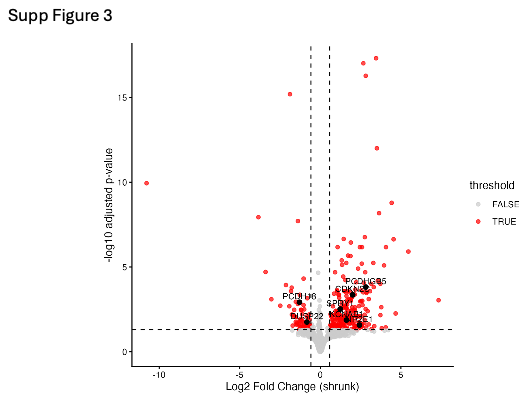

**Supplementary Figure 4. Volcano plot showing the number of upregulated and downregulated DEGs between LiR and LiNR in iPSC-derived neurons.** The x-axis represents shrunken Log2 fold changes, and the y-axis represents the –log10 adjusted p-value. Differentially expressed genes were identified using an absolute shrunken log2 fold change threshold of 0.58 and the statistical significance threshold described in the Methods section. Genes overlapping across at least 2 analyses (blood DMR-associated genes, neuronal DEGs and DMR-associated genes) are highlighted to emphasize convergent multi-omic signals associated with lithium response.
